# Sulfur oxidation and incomplete denitrification in the genus *Stappia*: insights from cultivation, comparative genomics, and environmental metagenomics

**DOI:** 10.64898/2026.12.10.772865

**Authors:** Tariq Ahmad, Sidra Erum Ishaq, Zhicheng Wang, Qingxue Tang, Xianghai Jiang, Yinzhao Wang, Tiantian Yu, Xiang Xiao, Fengping Wang

## Abstract

The genus *Stappia* occurs in diverse natural and engineered environments, yet its metabolic diversity and potential contributions to biogeochemical cycling remain poorly understood. Here, we integrated cultivation, physiological characterization, and comparative genomics, to investigate sulfur oxidation and denitrification within this genus. Strain ICDLI1TA098ᵀ, isolated from deep-sea sediment of the Mariana Trench and proposed as *Stappia sulfuroxidans* sp. nov., represents the first cultured member of a species-level lineage previously known only from metagenomic data. The isolate exhibited heterotrophic growth, oxidized thiosulfate and sulfide to sulfate, and reduced nitrate to nitrous oxide (N₂O). It also grew at hydrostatic pressures ranging from 0.1 to 40 MPa, with optimal growth at atmospheric pressure. Comparative genomic analysis revealed that all 18 *Stappia*-affiliated genomes harbored sqr and/or genes encoding components of the Sox system, suggesting that sulfur-oxidation potential is a conserved metabolic feature of the genus. Of the 12 genomes with predicted denitrification potential, nine, lacked the nitrous oxide reductase gene (nosZ), suggesting widespread potential for incomplete denitrification. Metagenomic analysis of public datasets revealed the occurrence of *Stappia* across diverse habitats, including a widespread vertical distribution within the Mariana Trench region (spanning bathypelagic depths of ∼4,000 m to hadal depths of >9,000 m), with relatively high abundances in activated sludge, wastewater, biofilms, and phycosphere communities. Together, these findings expand our understanding of the metabolic diversity of *Stappia* and identify this genus as a potential contributor to sulfur transformations and N₂O production in natural and engineered ecosystems.

**IMPORTANCE:** *Stappia* is a widely distributed but poorly characterized bacterial genus with largely unexplored biogeochemical functions. Here, we experimentally demonstrated sulfur oxidation and incomplete denitrification in a cultured representative of a previously uncultivated *Stappia* lineage. Comparative genomics revealed sulfur-oxidation potential in all analyzed genomes, suggesting that this capability is a conserved metabolic feature of the genus, alongside widespread potential for incomplete denitrification. Given its prevalence in particularly wastewater, activated sludge, and marine habitats, *Stappia* may represent an overlooked contributor to sulfur turnover and N₂O production. These outcomes provide a foundation for investigating the biogeochemical roles of this understudied genus across diverse ecosystems.

## INTRODUCTION

The genus *Stappia* (family *Stappiaceae*, class Alphaproteobacteria) comprises bacteria distributed across a wide range of environmental niches. Cultured representatives of this genus have been isolated from marine sediments, seawater, tidal flats, oysters, sponges, and rhizosphere soil (1–8). However, cultivation-based studies of *Stappia* have largely focused on taxonomic and general physiological characterization, and the broader metabolic diversity and ecological functions of this genus remain incompletely understood. In particular, the extent to which metabolic capabilities are conserved among phylogenetically distinct members of *Stappia* and how these capabilities may influence their ecological roles across different environments remain largely unresolved.

Advances in genome-resolved metagenomics have considerably expanded our understanding of microbial diversity beyond that represented by cultured microorganisms. Numerous *Stappia*-affiliated metagenome-assembled genomes (MAGs) have been recovered from diverse environments and are represented in the NCBI database and the Genome Taxonomy Database (GTDB), many of which correspond to lineages lacking cultured representatives (9). Furthermore, large-scale metagenomic resources, such as the Sandpiper database (10), provide opportunities to investigate the environmental distribution of these lineages beyond their previously recognized habitats. Although genome-based approaches provide valuable insights into microbial metabolic potential, the presence of metabolic genes does not necessarily establish their physiological functionality or ecological significance. Obtaining cultured representatives of previously uncultivated lineages and integrating experimental characterization with comparative genomics are therefore essential for bridging the gap between genome-predicted metabolic potential and experimentally demonstrated microbial functions (11, 12).

Among the metabolic processes of particular interest within *Stappia* are sulfur oxidation and denitrification, both of which have important implications for microbial energy metabolism and biogeochemical cycling (13). Microbial oxidation of reduced inorganic sulfur compounds, including sulfide and thiosulfate, contributes to sulfur turnover and provides opportunities for energy conservation in diverse environments. These processes are mediated by several enzymatic systems, including the sulfur oxidation multienzyme complex (Sox) and sulfide: quinone oxidoreductase (SQR), which are widely distributed among bacteria, including members of the Alphaproteobacteria (14–17). In heterotrophic bacteria, the capacity to oxidize reduced inorganic sulfur compounds may provide additional metabolic flexibility under varying environmental conditions (18). However, the distribution and conservation of sulfur oxidation pathways within *Stappia*, as well as their correspondence with experimentally demonstrated physiological activities, remain insufficiently characterized.

Denitrification represents another ecologically important respiratory process through which microorganisms sequentially reduce nitrate to nitrite, nitric oxide, nitrous oxide (N₂O), and ultimately dinitrogen (N₂). However, denitrification pathways are frequently modular, and the absence of specific pathway components can result in the accumulation or release of intermediate nitrogen species (18–21). In particular, microorganisms capable of reducing nitrate or nitrite to N₂O but lacking nitrous oxide reductase, encoded by *nosZ*, may contribute to N₂O production through incomplete denitrification. Given the role of N₂O as a potent greenhouse gas and an ozone-depleting substance, identifying microbial lineages with incomplete denitrification pathways is important for understanding biological sources of N₂O across ecosystems (21). The occurrence of *Stappia* in marine environments, wastewater, and other engineered systems, where sulfur and nitrogen transformations are particularly active (22, 23), raises questions regarding its potential contributions to these processes. Nevertheless, the prevalence of incomplete denitrification pathways within the genus and the physiological capacity of its members to produce N₂O remain poorly understood.

In this study, we investigated the metabolic diversity and ecological significance of *Stappia* by integrating cultivation-dependent physiological characterization, comparative genomics, and large-scale environmental metagenomic analysis. We isolated strain ICDLI1TA098ᵀ from deep-sea sediment of the Mariana Trench and identified it as the first cultured representative of a species-level lineage previously represented by the MAG *Stappia* sp048268045. Based on phylogenomic, phenotypic, and chemotaxonomic characterization, we propose this strain as the type strain of a novel species, *Stappia sulfuroxidans* sp. nov. Using this isolate, we experimentally assessed its nutritional mode, sulfur oxidation capabilities, and denitrification activity, together with its physiological growth characteristics. We further investigated the distribution and conservation of sulfur oxidation and denitrification pathways across 18 *Stappia*-affiliated genomes and examined the environmental distribution of the genus using publicly available metagenomic datasets. Notably, our metagenomic survey detected *Stappia* across a wide depth gradient within the Mariana Trench itself, ranging from ∼4,000 m to >9,000 m, reinforcing that this genus is indigenous to these extreme environments. By connecting experimentally validated physiological traits with genus-level genomic patterns and environmental occurrence, this study provides new insights into the metabolic versatility of *Stappia* and establishes a foundation for investigating its potential contributions to sulfur and nitrogen cycling in natural and engineered ecosystems.

## MATERIALS AND METHODS

### Sampling collection

Deep-sea sediment samples were collected from the Mariana Trench at GPS coordinates (11.11°N, 142.34°E). A sediment core was obtained using a multicorer during the cruise TS21-2 in 2021, with an overlying water depth of 9010.3 m at the sampling site. Immediately after retrieval, samples were placed into sterile, airtight Nasco® sampling bags and stored at 4°C until subsequent processing.

### Bacterial isolation, cultivation, and preservation

The sediment sample was mixed in artificial seawater (ASW) at a 1:100 (w/v) ratio. ASW was prepared as described previously (24) and contained the following components per liter: 26.00 g NaCl, 5.00 g MgCl₂·6H₂O, 1.40 g CaCl₂·2H₂O, 0.30 g NH₄Cl, 0.10 g KH₂PO₄, 0.50 g KCl, 1.00 mL trace element mixture, 1.00 mL vitamin mixture, 1.00 mL thiamine, and 1.00 mL vitamin B₁₂. To explore the cultivable bacterial diversity of hadal sediments, with particular emphasis on sulfur-oxidizing bacteria due to their ecological relevance in hadal environments (25, 26), a modified ASW-based enrichment medium was employed. The medium was prepared by supplementing ASW with sodium thiosulfate (Na₂S₂O₃·5H₂O; 10 mM) and sodium sulfide (Na₂S·9H₂O; 0.01%) as reduced sulfur substrates and low concentrations of organic nutrients (0.01%, w/v, each of yeast extract, glucose, and potassium acetate) to support the growth of heterotrophic and potentially mixotrophic bacteria. The resulting sediment suspension was inoculated into the enrichment medium and incubated at 25°C for 3-4 weeks.

Following the incubation, 1 mL of the culture was aseptically withdrawn under a sterile clean bench and serially diluted in ASW to 10^-6^. Aliquots of 70-100 µL from the 10^-3^-10^-^⁶ dilutions were then spread-plated onto sulfur agar medium and incubated at 25°C (27). After two-three weeks of incubation, single colonies were selected and purified on fresh agar plates. The purified strain, designated as ICDLI1TA098ᵀ was harvested from cultures grown on fresh agar plates for all analyses, except pH range growth tests, which were performed in liquid medium. For preservation, the purified colonies of strain ICDLI1TA098ᵀ were mixed with 0.25 mL of 25% (v/v) glycerol and cryopreserved at -80°C (28). Additionally, the strain has been deposited in the China General Microbiological Culture Collection Centre (CGMCC: 1.65216) and the Korean Collection for Type Cultures (KCTC: 18234) for long-term preservation and public access.

### 16S rRNA gene sequencing and phylogenetic analysis

Genomic DNA of the newly isolated strain was extracted using a DNeasy PowerSoil Kit (Qiagen, Germany) according to the manufacturer’s instructions. The 16S rRNA genes were then amplified by PCR using universal bacterial primers 27F and 1492R (29), and the PCR products were sequenced by Sunny Biotechnology (Shanghai, PR China). For bacterial identification, the obtained 16S rRNA gene sequence was blasted against the available sequences in the NCBI NR database (30). The 16S rRNA gene sequences of closely related strains were retrieved from GenBank (www.ncbi.nlm.nih.gov/genbank/) and aligned using MUSCLE (31). Phylogenetic analysis was performed using MEGA version 12.0 (32) with the Kimura two-parameter model (33). Phylogenetic trees were reconstructed using the maximum-likelihood (ML) (34) method with bootstrap values based on 1000 replications (35).

### Genome sequencing, assembly, and annotation

Genomic DNA of strain ICDLI1TA098ᵀ was commercially sequenced at Guangzhou Magigen Biotechnology (www.magigen.com), using the Illumina next-generation sequencing platform. Raw data were filtered to obtain clean reads, which were then assembled de novo into scaffolds (36). Genome assembly completeness was assessed using BUSCO at the gene content level (37). Coding genes were predicted using Glimmer3 (38). Non-coding RNA genes were predicted using tRNAscan-SE for tRNA (39), and RNAmmer for rRNA (40). Functional annotation of the coding genes was performed using the KEGG, COG, GO, Pfam, Swiss-Prot, and NCBI-NR databases via DRAM v1.2.0 (41–46). Comparative genomic analysis was performed between our strain and 17 *Stappia*-affiliated reference genomes downloaded from the NCBI database (version 273, accessed November, 2026); see Supplementary Table S1 for genomes detail). Functional annotation was conducted using eggNOG-mapper (v2.1.12), based on the eggNOG database (v5.0.2) (47, 48). Open reading frames (ORFs) were predicted using Prodigal (v2.6.3), and sequence alignment was carried out using Diamond (v2.1.9) with an E-value cutoff of 10^-5^. KEGG Orthology (KO) terms were subsequently assigned to assess metabolic capabilities, specifically focusing on core carbon and energy metabolisms, including carbon fixation/utilization pathways, sulfur oxidation, nitrate reduction, and pressure tolerance/adaptation mechanisms.

For taxonomic delineation, the average nucleotide identity (ANI) and average amino acid identity (AAI) values were calculated using FastANI (49) and CompareM (50), respectively, with default parameters, and computed between strain ICDLI1TA098ᵀ, and all *Stappia* type strains, and MAGs. The digital DNA-DNA hybridization (dDDH) value was estimated using the Genome-to-Genome Distance Calculator (GGDC 2.1) on the Type Strain Genome Server (TYGS) (51). Pairwise comparisons were performed using Genome BLAST Distance Phylogeny (GBDP) with the distance formula d4 (GGDC formula 2) and the “trimming” algorithm. Notably, the phylogenomic trees based on 1℃universally conserved marker genes (52) was constructed using GTDB-tk (version 2.6.1) (53). The tree was visualized using the interactive Tree of Life (iTOL) (54).

### Assessment of carbon metabolism, sulfur oxidation, nitrate reduction, and piezotolerance

To assess the chemotrophic growth capabilities of strain ICDLI1TA098ᵀ, it was cultivated in ASW medium supplemented with either glucose (10 mM) or potassium acetate (10 mM) as organic carbon sources, or sodium bicarbonate (10 mM) as the sole inorganic carbon source. ASW medium without any carbon supplement served as a negative control to determine the strain’s potential for atmospheric CO₂ fixation. All cultures were incubated at 25°C under aerobic conditions with shaking (180 rpm). Growth was monitored daily for 7 days by measuring optical density at 600 nm (OD₆₀₀). Doubling times were calculated during the exponential growth phase using the formula: doubling time = (Δt **×** ln2)/ln (OD₂/OD₁), where Δt is the time interval between two points in the exponential phase (t₂ - t₁), ln2 is the natural logarithm of 2, and OD₁ and OD₂ are the optical densities at t₁ and t₂, respectively (55, 56).

The thiosulfate oxidation capacity of strain ICDLI1TA098ᵀ was assessed by growing in sulfur medium amended with 10 mM sodium thiosulfate under aerobic conditions at optimal (25 ℃) temperature. Thiosulfate concentrations in the culture broth were determined at 2-day intervals using ion chromatography system (ICS-5000), following established biogeochemical protocol (57). Furthermore, to experimentally test the genomic potential for sulfide oxidation and nitrate reduction, the strain was inoculated into a medium where sulfide served as the electron donor and nitrate as the electron acceptor under anoxic conditions. Anoxic conditions were established by sparging the medium with argon gas before inoculation and maintaining cultures in sealed serum vials under an argon headspace to minimize background N₂ for subsequent measurement. The basal medium composition was identical to that of the sulfur medium, with the exception that thiosulfate was replaced with ∼100 µg/L of sodium sulfide (Na₂S·9H₂O) and potassium nitrate (KNO_3_) was added at a final concentration of 10 mM (∼1 g/L). The concentration of sulfide was quantified at 2-day intervals via the methylene blue method, with absorbance measured at a wavelength of 665 nm using a DR 5000 spectrophotometer (58). Sulfate production was monitored at the same time points using the barium sulfate turbidimetry method to confirm the complete oxidation of sulfide (59). Theoretical sulfate production was calculated based on the stoichiometric conversion of sulfide to sulfate, in which 1 µg of sulfide-S yields approximately 3 µg of sulfate (as SO₄²⁻) (60). This conversion factor was applied to validate the observed mass balance between sulfide consumption and sulfate production. Nitrate concentrations were monitored using an ICS-5000 (57), while headspace gas samples were collected at Day 0 to the final day at the same time interval, to determine the potential for N_2_O production using the gas chromatography approach (61). Total N₂O was then calculated by combining the measured headspace N₂O with the dissolved N₂O in the liquid phase, based on Henry’s law (62). These measurements were used to characterize anoxic sulfide oxidation in the presence of nitrate and, separately, to assess denitrification-related N₂O production under the same incubation conditions. All experiments were performed in duplicate, and uninoculated abiotic controls were included in parallel for all assays to account for background substrate concentrations or abiotic oxidation/reduction.

To evaluate piezotolerance, strain ICDLI1TA098ᵀ was cultured under standard conditions for 2-3 days to reach mid-exponential phase. Cells from 10 mL of culture were harvested by centrifugation at 8,000 rpm for 10 minutes, and the supernatant was discarded. The cell pellet was gently resuspended in ∼8 mL of fresh marine R2A medium with 10mM KNO3 as an electron acceptor and transferred into sterile 10 mL syringes under anoxic conditions. The syringe openings were sealed with tight-fitting three-way stopcock to prevent leakage, and the syringes were incubated at 25℃ in high pressure-retaining vessels at various hydrostatic pressures (i.e., 0.1, 25, 40, and 50 MPa) as shown in Supplementary Fig. S1 (63). Growth was monitored by measuring the optical density at 600 nm (OD₆₀₀) of 1 mL aliquots using a UV/visible spectrophotometer at day 0 and subsequently at two-day intervals until day 10.

### Phenotypic characterization

Cell morphology of strain ICDLI1TA098ᵀ was observed by transmission electron microscopy (Talos L120C G2, US). Cells from a fresh agar plate were fixed overnight with 4% (v/v) paraformaldehyde, washed three times with 1× PBS, and then observed (24). Gram-staining was performed using a Gram-staining kit (Qingdao Hope Bio-Technology Co., Ltd., China) according to the manufacturer’s instructions. Cell motility was tested on marine R2A swarming agar (0.5% agar, w/v).

The strain was tested for growth at 4, 10, 15, 20, 25, 30, 35, 40, 45, and 50°C. The ability of the strain to grow under varying salinity and pH conditions was examined using NaCl concentrations ranging from 0 to 10% (w/v) and pH values from 5.0 to 10.0 (in 0.5 pH unit increments). The pH of the medium was maintained at a final concentration of 0.05 M using buffer systems: Na₂HPO₄/citric acid (pH 5.0-7.0), Tris/HCl (pH 8.0-9.0), and Na₂CO₃/NaHCO₃ (pH 9.0-11.0), following standard protocols (64). A UV/visible spectrophotometer was used to measure the absorbance of the bacterial solution at a wavelength of 600 nm (OD₆₀₀) to indirectly reflect the growth status of the strains under different conditions. Anaerobic growth was tested by culturing the strains in marine R2A broth amended with 5 mM nitrate (as an electron acceptor) and 0.02% (w/v) resazurin (as a redox potential indicator) (65).

Physiological and biochemical characteristics were determined using API ZYM, API 20NE, API 32GN, and 50CH Microplate systems (all from bioMérieux), according to the manufacturer’s instructions. Catalase activity was assessed by bubble production in 3% (v/v) H₂O₂, and oxidase activity was examined using an oxidase reagent kit (bioMérieux). All tests were performed in triplicate.

### Chemotaxonomic profiling

To analyze cellular fatty acids, extraction, methylation, and analysis were performed according to the standard protocol of the Sherlock Microbial Identification System (MIDI) (66). Polar lipids analysis was performed using a modified Bligh and Dyer extraction protocol (67), in which dichloromethane was used in place of chloroform. Approximately 1 × 10⁹ cells were harvested per sample, and platelet-activating factor (PAF, 10 μM) was added as an internal standard prior to extraction. Two biological replicates and one negative control were analyzed for each condition. Lipid extracts were separated on an ACE Excel 3 C18 column (150 × 2.1 mm) using an Agilent 1290 UHPLC coupled to a Bruker impact II qTOF mass spectrometer, with a methanol/isopropanol gradient at 0.2 mL min⁻¹. Raw data were converted to mzML format using MSConvert (68), processed in MS-DIAL for peak detection and annotation, and further refined by feature-based molecular networking (FBMN) in GNPS (69). Lipid abundances were semi-quantitatively normalized to the PAF internal standard (70).

### Ecological distribution analysis

The <u>Sandpiper</u> metagenomic database (v.2.1.1, accessed 5 December 2026) was screened for the genus *Stappia* including the strain ICDLI1TA098ᵀ or its closest relative to assess their ecological distribution. Sandpiper currently profiles 913,071 public metagenomes using SingleM marker-gene analysis, enabling accurate species detection even without genomic representation (10). Environmental association was determined based on the prevalence and relative abundance across broad habitat categories. This approach provided comprehensive insights into the ecological niche of strain ICDLI1TA098ᵀ in comparison with its phylogenetic relatives and closest MAGs.

#### Amplicon sequencing and *V4 region* comparative analysis

To assess the presence and relative abundance of the isolated taxon, 16S rRNA gene amplicon sequencing was performed on the studied Mariana Trench sediment sample. DNA was extracted using the DNeasy PowerSoil Kit (Qiagen), and the V4 region was amplified with primers 515F (5′-GTGYCAGCMGCCGCGGTAA-3′) and 806R (5′-GGACTACNVGGGTWTCTAAT-3′) (71). Amplicons were sequenced on an Illumina NovaSeq 6000 platform and analyzed using QIIME 2 (v.2023.5), with ASVs inferred via the DADA2 plugin (parameters: -p-trim-left-f 0, -p-trim-left-r 0, -p-trunc-len-f 245, -p-trunc-len-r 230) (72, 73). To determine whether the novel isolate was represented in the dataset, its full-length 16S rRNA gene was retrieved from the genome assembly. To match the primer-free DADA2 ASVs, the ∼253 bp primer-free V4 region of the isolate was extracted in-silico by locating the 515F binding site and the reverse complement of the 806R binding site, and excising the intervening fragment. This isolate V4 sequence was queried against the ASVs using BLASTn (v.2.10.1); a 100% identity over 253 bp confirmed the exact ASV representing the isolate, following previous approaches (74).

## RESULTS AND DISCUSSION

### Phylogenetic analysis and taxonomic position

The nearly full-length 16S rRNA gene sequence of strain ICDLI1TA098ᵀ (1475 bp) was analyzed using the NCBI BLASTn tool. Sequence comparisons revealed that strain ICDLI1TA098ᵀ is affiliated with the genus *Stappia*. It exhibited the highest 16S rRNA gene sequence similarity with *Stappia stellulata* NBRC 15764ᵀ (98.65%), a marine sediment isolate from the Atlantic Ocean (1), followed by *Stappia indica* B106ᵀ (98.08%), which was obtained from deep seawater of the Indian Ocean (2), *Stappia taiwanensis* CC-SPIO-10ᵀ (97.48%), originating from coastal thermal spring in Taiwan (4), and *Stappia albiluteola* F7233ᵀ (96.03%), recovered from coastal sediment in China (5). These sequence similarity values fall at or below the established threshold criterion for prokaryotic species delineation (98.65%) (75), indicating that our strain represent potential novel species within the genus *Stappia*. Additionally, in the maximum-likelihood (ML) phylogenetic tree (Supplementary Fig. S2), strain ICDLI1TA098ᵀ clustered with the members of *Stappia*, confirming its taxonomic placement as novel species within the genus.

### Genomic relatedness and species delineation

To establish the taxonomic position of strain ICDLI1TA098ᵀ, we calculated genomic relatedness indices against its closest phylogenetic neighbors, including both validly published species and MAGs obtained from the GTDB (Release11-RS232). For strain ICDLI1TA098ᵀ, OrthoANI and AAI values against cultivated and uncultivated (MAGs-derived) members of the genus *Stappia* ranged from 76.9 to 99.1% and 68.6 to 99.5%, respectively (Table 1), with dDDH estimates remaining well below the 70% species delineation threshold (76), as shown in Supplementary Table S2. The highest genomic similarities were consistently observed with uncultured *Stappia*-affiliated MAGs rather than any described type strains, with the highest OrthoANI (99.1%) and AAI (99.5%) values found against *Stappia* sp048268045 (Table 1).

**TABLE 1.** OrthoANI and AAI values between ICDLI1TA098ᵀ and related reference strains/MAGs.

| **Query genome** | **Reference genome** | **OrthoANI (%)** | **AAI (%)** |
|---|---|---|---|
| **ICDLI1TA098<sup>T</sup>**<br>(GCA 054880955) | *Stappia* sp048268045\* GCA 048268045 | 99.1 | 99.5 |
|  | *Stappia* sp002722295\* GCA 002722295 | 81.8 | 79.8 |
|  | *Stappia indica* SBBC 49<sup>T</sup> GCA 001696535 | 81.6 | 76.1 |
|  | *Stappia* sp023507705\* GCA 023507705 | 81.3 | 76.1 |
|  | *Stappia* sp900185725\* GCA 900185725 | 81.2 | 75.9 |
|  | *Stappia* sp965276915\* GCA 965276915 | 81.1 | 76.7 |
|  | *Stappia* sp002709505\* GCA 002709505 | 79.9 | 74.3 |
|  | *Stappia stellulata* DSM 5886<sup>T</sup> GCA 000423705 | 79.7 | 74.7 |
|  | *Stappia taiwanensis* CCM 7757<sup>T</sup> GCF 014635285 | 79.5 | 74.4 |
|  | *Stappia* sp900105595\* GCA 900105595 | 79.5 | 74.7 |
|  | *Stappia albiluteola* F7233<sup>T</sup> GCA 014050225 | 77.9 | 69.1 |
|  | *Stappia sediminis* BGMRC 2046<sup>T</sup> GCA 009826895 | 76.9 | 68.6 |

Note: \* represents MAGs (uncultured species)

The ANI and AAI values between strain ICDLI1TA098ᵀ and *Stappia* sp048268045 exceeded the commonly accepted species-level thresholds of 95-96% (77, 78), indicating that they belong to the same species-level genomic lineage. As *Stappia* sp048268045 has no validly published species name and lacks a cultured representative, strain ICDLI1TA098ᵀ represents the first cultured isolate of this lineage. This close genomic relationship was further supported by the GTDB-Tk phylogenomic tree (Fig. 1), in which strain ICDLI1TA098ᵀ formed a strongly supported subclade with *Stappia*-affiliated MAGs. Specifically, it clustered most closely with *Stappia* sp048268045, while remaining more distantly related to cultured species. All these taxa were nevertheless placed within the broader *Stappia* clade. Importantly, ANI and AAI values between strain ICDLI1TA098ᵀ and all validly published *Stappia* type strains remained below the commonly used species-level thresholds (Table 1), indicating that the isolate does not belong to any currently described species. Therefore, strain ICDLI1TA098ᵀ is proposed as the type strain of a novel species, *Stappia sulfuroxidans* sp. nov.

**Fig. 1.**
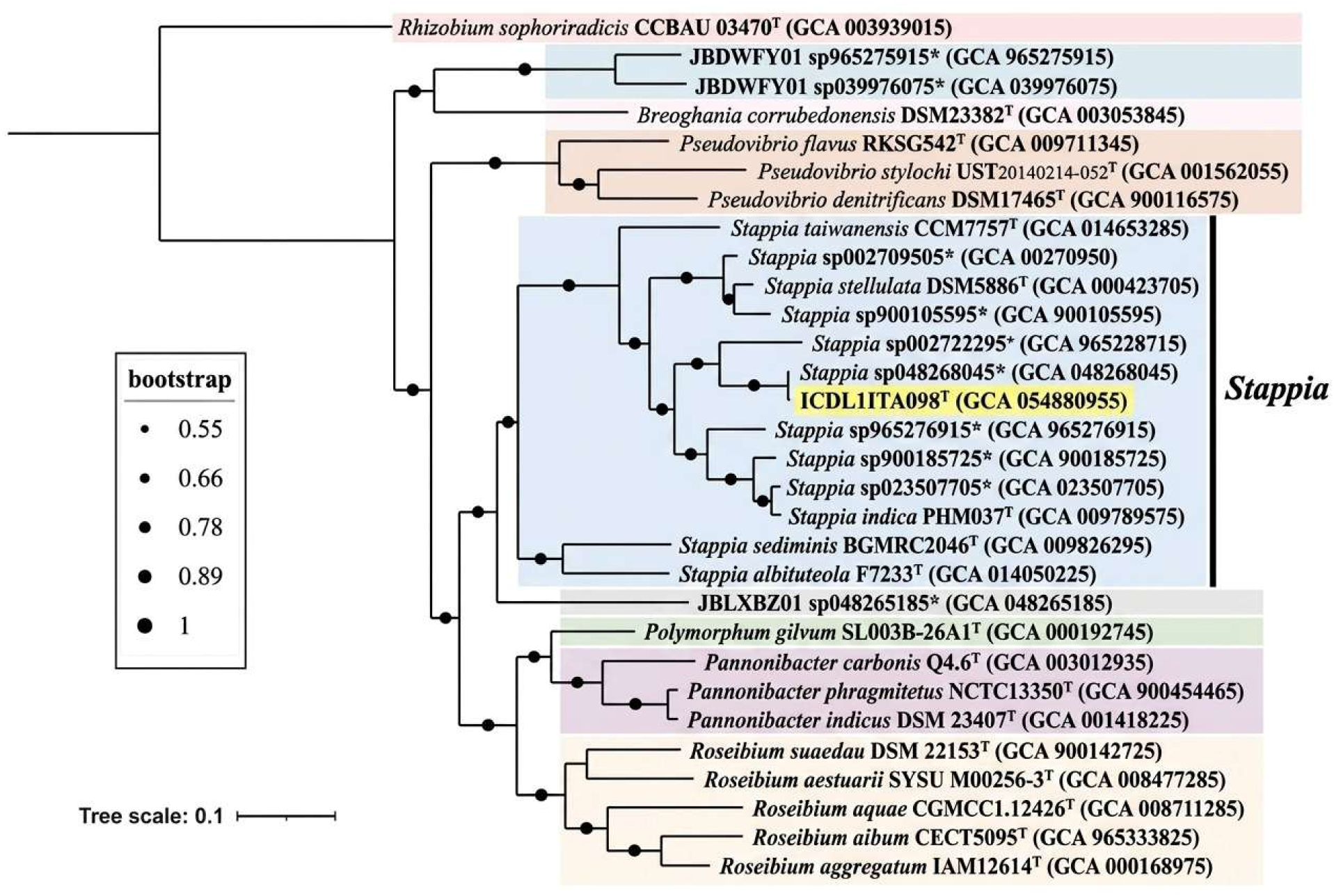
Maximum-likelihood phylogenetic tree based on 1℃onserved bacterial marker genes illustrating the relationship of strain ICDLI1TA098^T^ within the genus *Stappia* (family *Stappiaceae*). *Rhizobium sophoriradicis C*CBAU 03470^T^ serves as the outgroup. Different genera are distinguished by color. Nodes are marked with circles representing bootstrap values (1,000 replicates), with sizes indicating confidence levels; see legend (left). Parentheses contain GenBank assembly accessions. Asterisks (*) denote (uncultured) proposed taxa genomes obtained from the GTDB. Scale bar: 0.1 substitutions per nucleotide position.

### Genomic features

The genome of strain ICDLI1TA098^T^ (accession no. GCA 054880955) had a genome of 4,519,322 bp comprising 4,087 genes (total gene length 4,022,304 bp; 89.0% of the genome). Its GC-content is 66.07%, with no plasmids detected. This strain contained 7 rRNAs (3×5S, 2×16S, 2×23S) and 46 tRNAs. Annotation of its 4030 predicted ORFs resulted in 3,918 hits to NCBI-NR, 3,901 to KEGG, 3,027 to COG, 2,962 to Swiss-Prot, 2,255 to GO, 3,578 to Pfam, and 102 to CAZy. These genomic features and annotation statistics are enlisted in Supplementary Table S3.

### Genomic architecture and comparative Analysis

Genome-scale pathway reconstruction of strain ICDLI1TA098ᵀ was performed using FigureLabs.ai (https://figurelabs.ai) based on KEGG annotation files (Fig. 2). Together with comparative genomic analysis of 17 additional *Stappia* strains, revealed a conserved core carbon, sulfur, and nitrogen metabolic architecture across the genus.

**Fig. 2.**
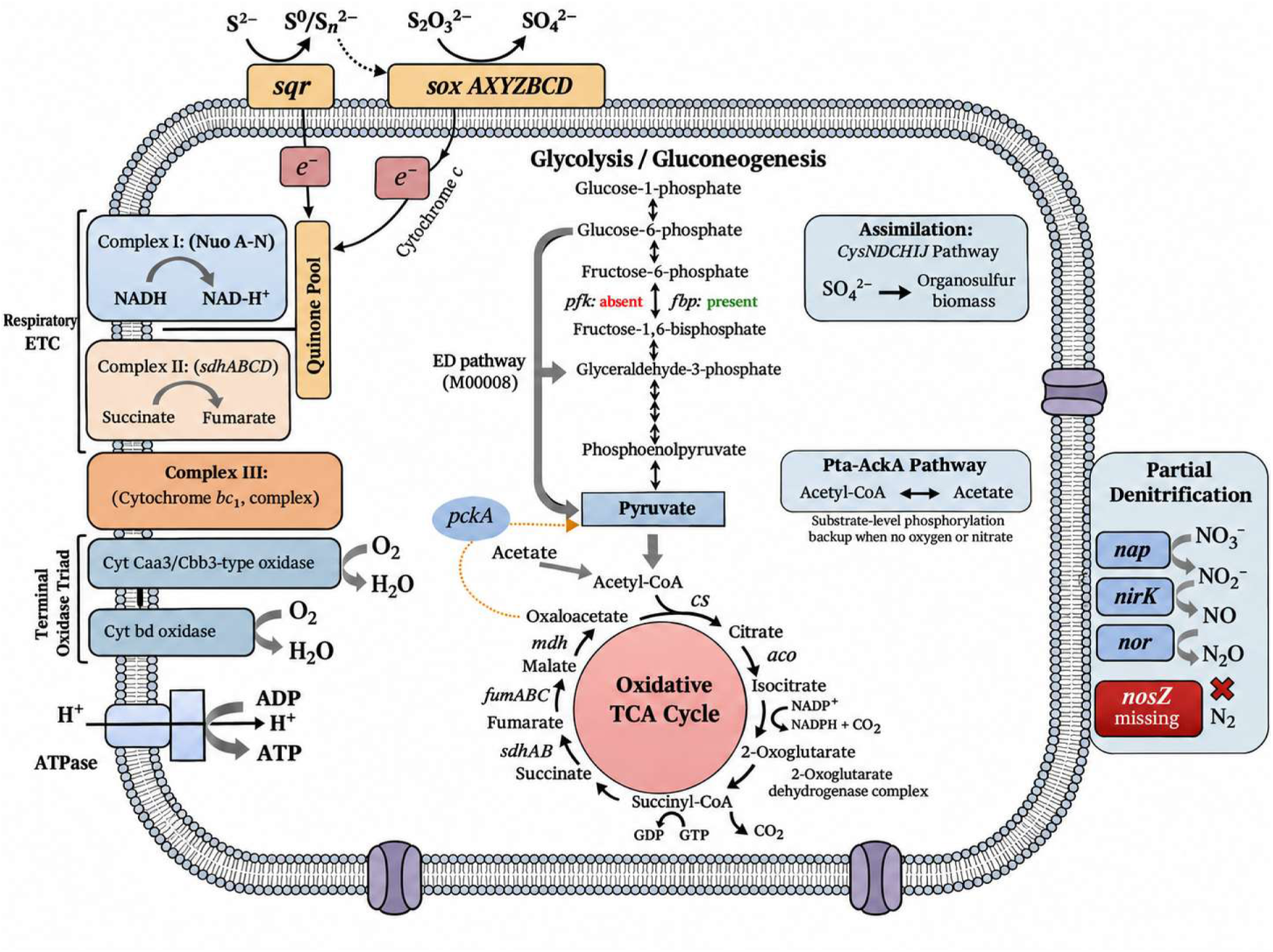
Schematic overview of the central metabolic pathways and respiratory processes reconstructed from the genome of strain ICDLI1TA098ᵀ. The diagram illustrates the genomic potential for sulfur oxidation (*sqr* and *sox*), respiratory electron transport, central carbon metabolism, sulfate assimilation, and partial denitrification. The absence of *nos*Z indicates that the strain lacks the annotated genetic potential to reduce N₂O to N₂. The reconstructed pathways represent genome-based predictions and do not necessarily indicate experimentally verified activities. Abbreviations: *sqr*, sulfide oxidoreductase; *sox*, sulfur oxidation multienzyme complex; *nap*, periplasmic nitrate reductase; *nirK*, copper-containing nitrite reductase; *nor*, nitric oxide reductase; *nosZ*, nitrous oxide reductase; *Cyt*, cytochrome; *pfk*, phosphofructokinase; *fbp*, fructose-1,6-bisphosphatase; ED, Entner-Doudoroff pathway; *pckA*, phosphoenolpyruvate carboxykinase. Figure created using FigureLabs.ai.

Analysis of core carbon metabolism genes revealed a conserved architecture across all 18 *Stappia* strains (Supplementary Table S4). The gene encoding phosphofructokinase (*pfk*) was absent in all strains, indicating an incomplete glycolysis pathway (79). Instead, the Entner-Doudoroff (ED) pathway, comprising glucose-6-phosphate 1-dehydrogenase (*zwf*), phosphogluconate dehydratase (*edd*), and 2-dehydro-3-deoxyphosphogluconate aldolase (*eda*), was generally present, suggesting it as the primary route for glucose catabolism (80). A complete oxidative TCA cycle was conserved across the genus, with all key genes including citrate synthase (*cs*), aconitate hydratase (*aco*), isocitrate dehydrogenase (*icd*), 2-oxoglutarate dehydrogenase E1 (*sucA*), succinate dehydrogenase (*sdhA-D*), fumarate hydratase (*fumC*), and malate dehydrogenase (*mdh*) present in all strains (81). Additionally, fructose-1,6-bisphosphatase II (*fbp*), a key gluconeogenic enzyme (82), was consistently present across all genomes, enabling biosynthesis from TCA cycle intermediates. The pta-ackA pathway, which interconverts acetyl-CoA and acetate, was also present, providing a substrate-level phosphorylation backup when oxygen or nitrate is limiting (82).

The respiratory chain of strain ICDLI1TA098ᵀ and all other *Stappia* strains is complete, comprising Complexes I-V. All 14 subunits of NADH dehydrogenase (*nuoA-N*), succinate dehydrogenase (*sdhA-D*), ubiquinol-cytochrome c reductase (*petA-C*), and F-type ATP synthase (*atpA-I*) were universally present, confirming a functional oxidative phosphorylation system (83). Terminal oxidase composition varied across strains, with ICDLI1TA098ᵀ possessing the high-affinity *cbb₃*-type cytochrome c oxidase (*ccoNOPQ*), the low-affinity *caa₃*-type cytochrome c oxidase (*coxABC*), and the *cydA* subunit of the *bd*-type ubiquinol oxidase, though *cydB* and *cydX* were absent. This oxidase repertoire, conserved across most strains, confers metabolic flexibility for growth under varying oxygen tensions (83, 84). Briefly, the absence of *pfk*, coupled with the presence of the ED pathway, oxidative TCA cycle, gluconeogenic capacity, *pta-ackA* pathway and versatile respiratory chain, suggests a metabolic strategy in which glucose is catabolized via the ED route, with full oxidation of acetyl-CoA through the TCA cycle. Gluconeogenesis supports anabolic demands, while the *pta-ackA* pathway ensures energy generation under anaerobic/microaerobic conditions. The respiratory chain drives oxidative phosphorylation across varying oxygen tensions consistent with a chemolithoheterotrophic lifestyle adapted to the deep-sea environment.

Furthermore, the comparative genomic analysis revealed that the genus *Stappia* possesses a remarkably conserved genetic repertoire for sulfur oxidation and nitrate reduction (Fig. 3A and 3B); functions that have received little attention in this group. The *sqr* gene, which oxidizes sulfide to elemental sulfur or polysulfide (28), was present in almost all strains except *Stappia* sp048268045. ICDLI1TA098ᵀ harbored a single copy, whereas copy numbers in the remaining strains ranged from 1 to 4 across the genus. The complete *sox* multienzyme complex (*soxAXYZBCD*) for thiosulfate oxidation to sulfate (14) was universally present in ICDLI1TA098ᵀ and all other strains, with the exception of *S. albiluteola* F7233ᵀ (which lacked the entire complex) and a small subset of strains that lacked only *soxZ*. The assimilatory sulfate reduction pathway (*cysNDCHJI*) was largely conserved across all strains, enabling the synthesis of sulfur-containing amino acids (85), though a few strains lacked one or more *cys* genes; most notably *S.* sp002709505, which lacked three components (Fig. 3A).

**Fig. 3.**
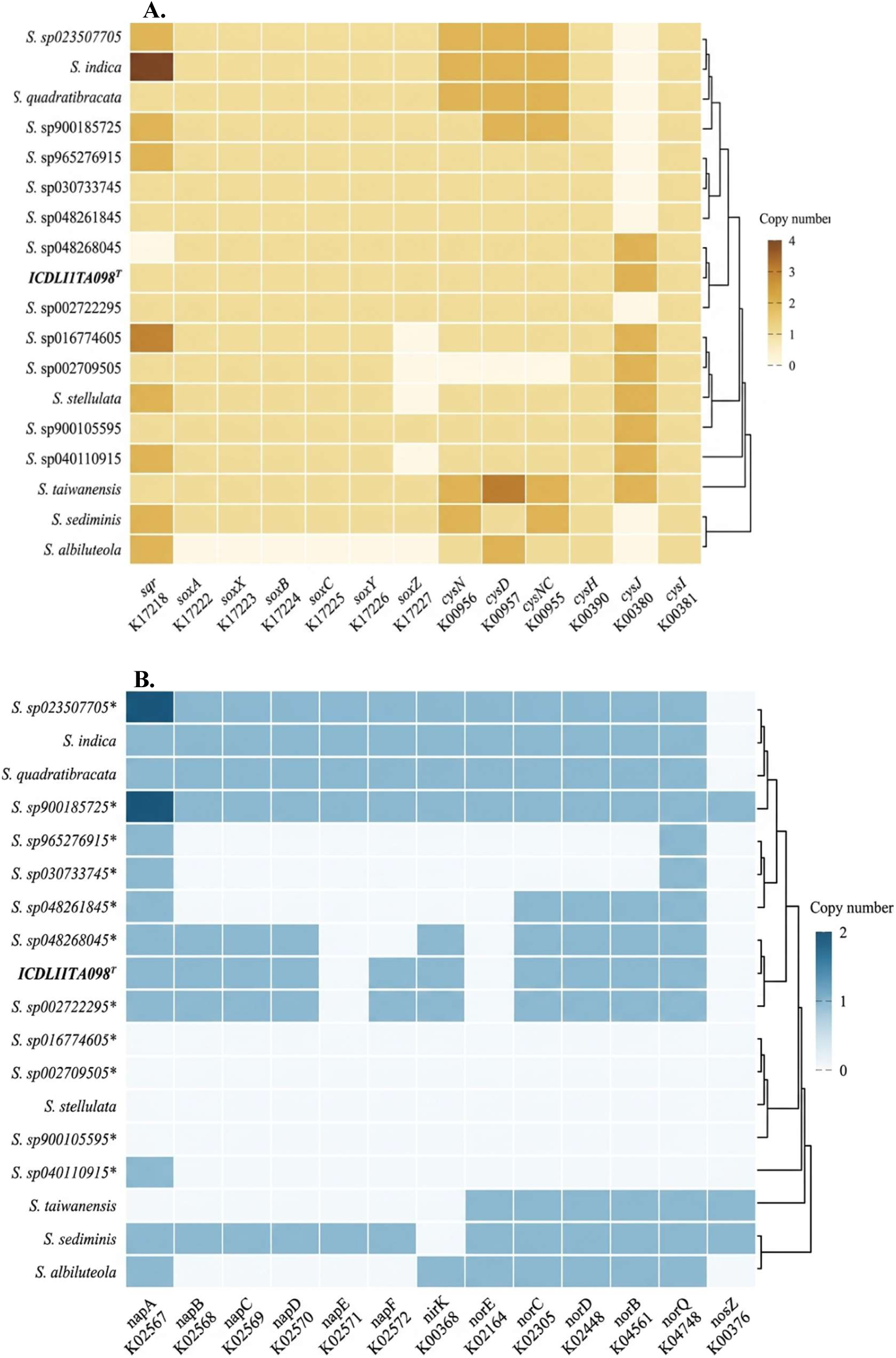
Genomic distribution of sulfur and nitrogen metabolism genes in *Stappia*. Heatmaps illustrating the presence and copy number variation of A. sulfur oxidation (*sqr*, *soxAXYZBCD*) and assimilation genes (*cysNDCHJI*) and B. denitrification genes (*napA*-*F, nirK, norCBQD* and *nosZ*) across 18 *Stappia* strains. Color intensity corresponds to copy number (darker = higher), and transparent indicates absence. Strains with similar gene copy numbers cluster phylogenetically, linking relatedness to conservation of sulfur and nitrogen metabolism genes.

The near-universal presence of *sqr* and the *sox* complex across the genus indicates a genetic capacity for sulfide and thiosulfate oxidation, linking reduced sulfur compounds to energy conservation via the respiratory chain (28, 25). The largely conserved assimilatory sulfate reduction pathway further supports metabolic flexibility in sulfur-limited niches (85). Given the genus’s high abundance in engineered systems and its widespread occurrence in marine habitats, these traits may have substantial biogeochemical implications, contributing to sulfur turnover in both anthropogenic and natural ecosystems (22).

Regarding the nitrogen metabolism, the periplasmic nitrate reductase system (*napA-F*) was present in ICDLI1TA098ᵀ and seven other strains, whereas the remaining strains lacked most of the *nap* components. The copper-containing nitrite reductase (*nirK*) was present in ICDLI1TA098ᵀ and 8 of the 17 strains, while the nitric oxide reductase system (*norB, norC, norD, norQ*) was complete in ICDLI1TA098ᵀ and variably present across the genus (Fig. 3B). Notably, nitrous oxide reductase (*nosZ*) was absent in ICDLI1TA098ᵀ and 8 of the other 11 potential denitrifying strains, with only *Stappia sediminis, Stappia taiwanensis* and *Stappia* sp900185725 harboring this gene, indicating that most *Stappia* strains may release N₂O as the terminal denitrification product (83, 86).

Considering, the relatively high abundance of *Stappia* in activated sludge and wastewater metagenomes (Supplementary Table S9A), these environments warrant further investigation into its possible contribution to N₂O production during biological nitrogen removal (34). N₂O is a potent greenhouse gas, with a global warming potential approximately 300 times that of CO₂ over a 100-year period, and contributes to stratospheric ozone depletion (32). Although strain ICDLI1TA098ᵀ produced N₂O under laboratory conditions in organic-rich medium containing 10 mM nitrate, the extent to which *Stappia* contributes to N₂O emissions in wastewater treatment systems remains to be determined.

Overall, these metabolic features position the genus *Stappia* including strain ICDLI1TA098ᵀ as genetically equipped and ecologically relevant participants in sulfur and nitrogen biogeochemical cycles. Gene copy numbers for sulfur and nitrogen metabolism are listed in Supplementary Tables S5a and S5b.

### Physiological experiments validating the genomic potentials

#### Heterotopic growth validation

The physiological experiments were conducted to confirm the genomic predictions regarding the chemotrophic capabilities of our strain ICDLI1TA098ᵀ. As illustrated in the Fig. 4, this strain demonstrated robust proliferative growth when cultivated with glucose or acetate as the sole carbon source. The doubling time during exponential growth was approximately 1.4 days on glucose and 1.5 days on acetate. Conversely, no detectable growth was observed when inorganic carbon (NaHCO₃) was supplied as the exclusive carbon substrate. Additionally, when the strain was grown in ASW medium without any supplemented carbon source, no growth was detected, ruling out the possibility of utilizing atmospheric CO₂ as a carbon source. Accordingly, these findings confirm its heterotrophic growth and demonstrate the absence of complete autotrophic carbon fixation pathways, which is consistent with the genomic potential predicted for this strain.

**Fig. 4.**
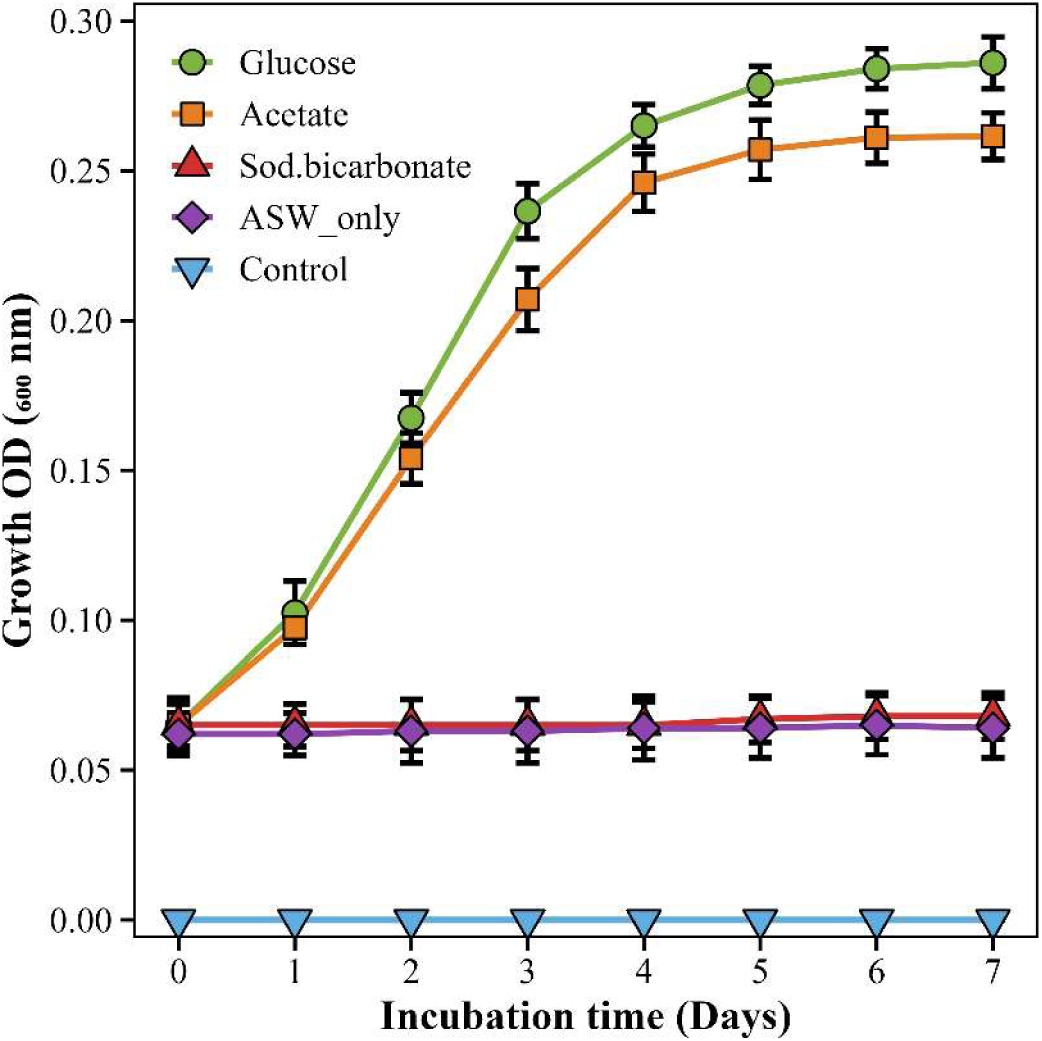
Growth curves of strain ICDLI1TA098^T^ in ASW-based medium under different carbon source conditions to determine its nutritional mode. Glucose and acetate were used to assess heterotrophic growth; Autotrophic growth was evaluated using ASW alone (to test atmospheric CO₂ fixation) and ASW supplemented with NaHCO₃ (as an inorganic carbon source). An abiotic control (ASW only, no bacterial inoculation) was also included to check for any potential contamination. Error bars represent the standard deviation (SD) from two biological replicates. Error bars were included for all data points; however, standard deviations for the control groups, were too small to be visible, falling within the symbol size in the figure.

#### Sulfur oxidation and incomplete denitrification by strain ICDLI1TA098ᵀ

The sulfur oxidation and nitrate reduction capabilities of strain ICDLI1TA098ᵀ, initially predicted from genomic analysis, were experimentally evaluated through activity assays (Fig. 5). Under aerobic conditions, the strain consumed nearly all of the supplied thiosulfate (10 mM) within 8 days, yielding approximately 17.5 mM sulfate (Fig. 5A), consistent with the theoretical stoichiometry of thiosulfate oxidation and the predicted functionality of the Sox pathway (14). Under anoxic conditions, sulfide was nearly completely depleted (100 µg/L) within 6 days, accompanied by sulfate accumulation to approximately 240 µg/L (Fig. 5B), representing approximately 80% of the theoretical sulfate yield. Comparatively minor changes in the abiotic controls supported the biological contribution to sulfur oxidation.

**Fig. 5.**
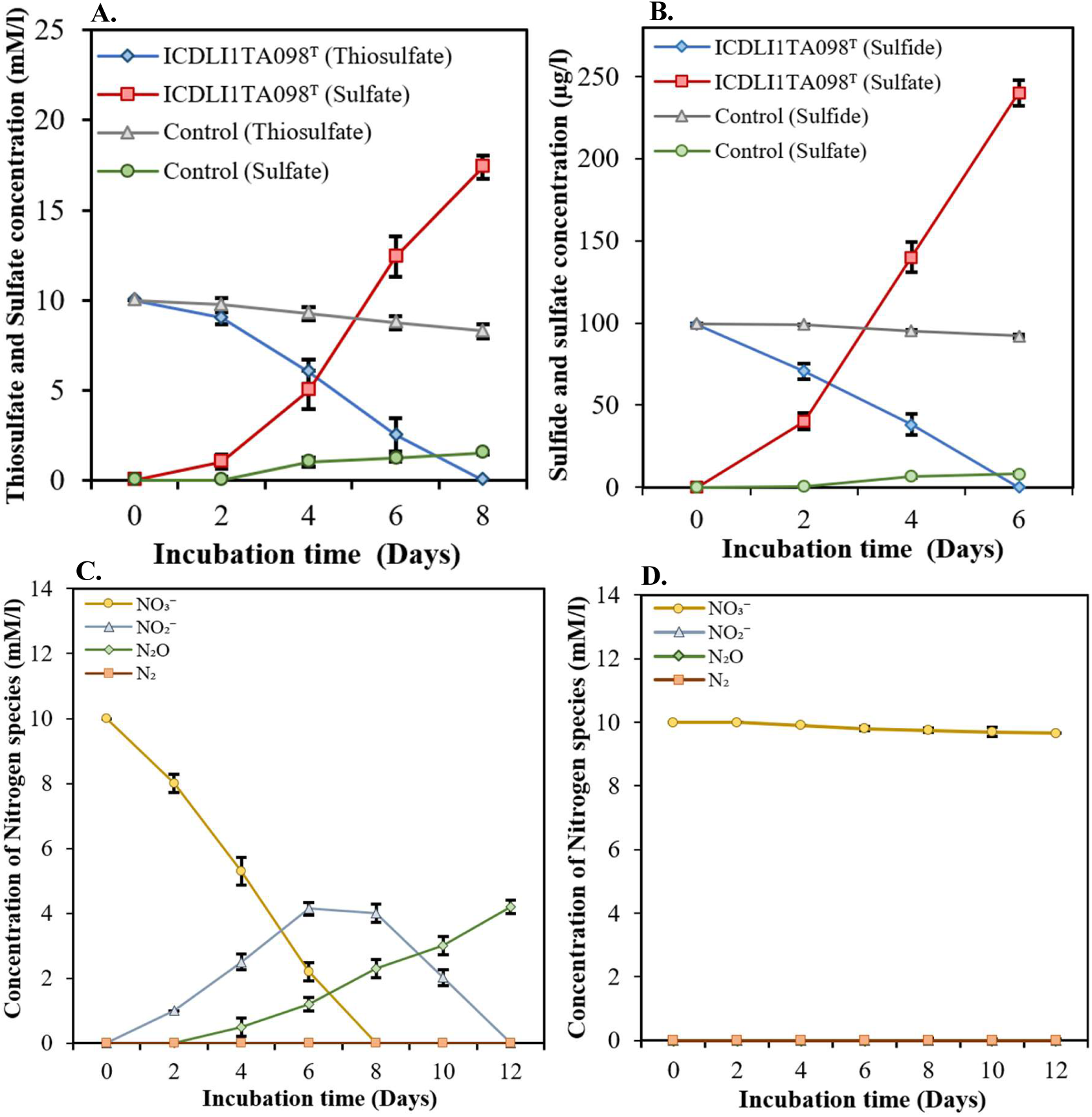
Sulfur oxidation and nitrate reduction by strain ICDLI1TA098^T^. A. Thiosulfate oxidation and B. Sulfide oxidation by strain ICDLI1TA098^T^, with abiotic controls (no bacteria) included for each. C. Nitrate (NO₃⁻) reduction to N₂O by strain ICDLI1TA098^T^, and D. NO₃⁻ depletion in the abiotic control (no bacteria). Error bars represent the standard deviation from two biological replicates. Error bars were included for all data points; however, some were too small to be discernible particularly of the control groups, and are obscured by the symbols.

Nitrate (10 mM) was nearly completely depleted within 8 days, accompanied by transient nitrite accumulation and subsequent production of total N₂O (∼4.2 mM), with no detectable N₂ accumulation (Fig. 5C, D). This pattern is consistent with the genomic presence of nap, nirK, nor and the absence of nosZ, supporting an incomplete denitrification pathway terminating at N₂O. Because the supplied sulfide was insufficient to account for the observed nitrate reduction, the organic substrates in the medium (glucose and acetate) likely served as the primary electron donors (87); however, their individual contributions were not determined. Accordingly, sulfide oxidation and nitrate reduction represent demonstrated metabolic capabilities under the tested conditions rather than evidence of direct energetic coupling (13, 18).

Collectively, these findings demonstrate the capacity of strain ICDLI1TA098ᵀ for sulfur oxidation and incomplete denitrification, suggesting its potential involvement in sulfur and nitrogen transformations in hadal sediment environments where reduced sulfur compounds and nitrate coexist (88). Nevertheless, the functional coupling of these processes and their in-situ ecological significance remain to be established.

#### Piezotolerance of Strain ICDLI1TA098ᵀ

The isolate grew at 0.1-40 MPa, with the significant growth at 0.1 MPa and strong inhibition at 50 MPa (Supplementary Fig. S3), which defines it as piezotolerant rather than piezophilic. This is well below the ∼90 MPa at its source depth, a gap expected when strains are held at atmospheric pressure for long periods (89, 90). None of the genetic features associated with piezophily was found in the isolate or the 17 comparator genomes; the *toxR-rseC/recD* system, pressure-inducible *cydAB/cydDC* operons, elongated 16S rRNA helices, or piezophile-specific genomic islands (91–95). Instead, all 18 genomes encode general stress-response and membrane-remodeling functions, including the heat-shock regulon, *cfa*, *desA*, and oxidative-stress defenses (96–98). The isolate’s fatty acid profile was also dominated by monounsaturated fatty acids (∼86%), which may help maintain membrane fluidity under high pressure (99). However, as this profile is also characteristic of the genus (13, 14, 16), its contribution to the observed pressure tolerance remains uncertain.

### Phenotypic characters

#### Morphology and growth conditions

Strain ICDLI1TA098ᵀ is Gram stain negative, motile, rod-shaped bacterium, approximately 500-600 nm in width and 1.2-1.5 µm in length, with a single polar flagellum extending smoothly from one side of the cell body (Fig. 6A). On marine R2A agar at 25°C, it formed off-white to pale yellowish-beige, small, circular colonies with regular, entire margins within 2-3 days (Fig. 6B). The strain grew at 4-45°C (optimum, 25°C), at pH 5.0-9.0 (optimum, pH 7), and in 0.5-6.0% NaCl (w/v) (optimum, 2.0-3.0%).

**Fig. 6.**
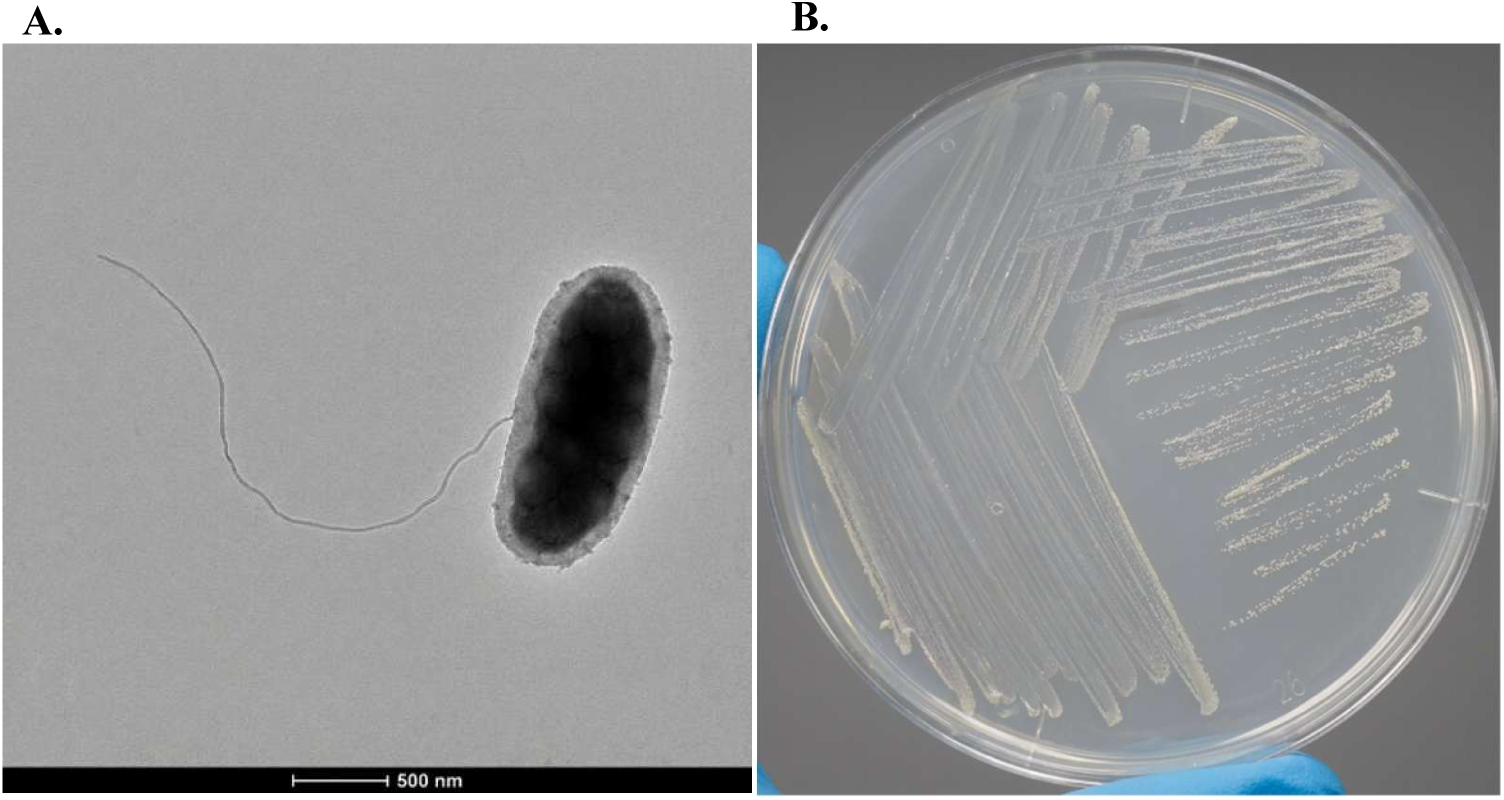
Morphology and colony appearance of strain ICDLI1TA098ᵀ. (A) Transmission electron micrograph of a negatively stained cell showing a single polar flagellum. Scale bar, 500 nm. (B) Colony morphology on marine R2A agar after 2-3 days of incubation.

#### Biochemical and Enzymatic Characterization

In API 20NE tests, strain ICDLI1TA098ᵀ was positive for nitrate reduction (NO₃) and oxidase (OX), while all other tests in the panel were negative. API ZYM analysis revealed positive activity for alkaline phosphatase, esterase (C4), esterase lipase (C8), leucine arylamidase, valine arylamidase, acid phosphatase, and naphthol-AS-BI-phosphohydrolase, with all other enzymes tested being negative. Carbohydrate fermentation profiling using API 50 CH showed that strain ICDLI1TA098ᵀ fermented a broad range of sugars, including glycerol, L-arabinose, D-xylose, D-glucose, esculin, D-tagatose, D-fucose, L-fucose, D-arabitol, and L-arabitol (strong positive), with slightly positive reactions for L-xylose, adonitol, methyl-βD-xylopyranoside, D-fructose, salicin, D-cellobiose, D-maltose, D-lactose, D-raffinose, D-turanose, D-lyxose, gluconate, and 5-ketogluconate. All remaining carbohydrates tested were negative, with results summarized in Supplementary Table S6.

### Chemotaxonomic profile

#### Cellular fatty acid composition

The cellular fatty acid profile of strain ICDLI1TA098ᵀ was dominated by monounsaturated fatty acids, with C18:1 ω9c (41.02%), C18:1 (28.65%), and C19:1 (16.43%) as the major components. Smaller amounts of C16:0 (7.69%), C18:0 (2.54%), C16:1 (1.51%), and other saturated fatty acids were also detected (Supplementary Table S7). This profile, characterized by a high proportion of monounsaturated fatty acids, is consistent with the genus *Stappia* (2, 3, 5), supporting the placement of strain ICDLI1TA098ᵀ within this genus.

#### Polar lipid composition

Strain ICDLI1TA098ᵀ exhibited a polar lipid profile comprising phosphatidylcholine (PC), sphingolipids (SL), sphingomyelin (SM), N-acyl glycine (NAGly), Phosphatidylserine (PS), and phosphatidylethanolamine (PE) as major components, along with several minor polar lipids (Supplementary Table S8). While PC and PE are commonly found as major component in closely related *Stappia* species (2, 3, 5), the broader diversity of polar lipids observed in this strain clearly distinguishes it from its phylogenetic neighbors.

#### Global distribution of *Stappia* and the hadal origin of strain ICDLI1TA098ᵀ

Analysis of publicly available metagenomes using the Sandpiper database (v2.1.1) revealed the widespread distribution of the genus Stappia across diverse environments (Fig. 7A). The genus was frequently detected in engineered environments, particularly activated sludge and wastewater, as well as freshwater, soil, biofilms and host-associated niches, including the phycosphere, protists, sea cucumbers, plant roots and human gut. Although *Stappia* was also detected in marine sediments, seawater and corals, its relative abundance in these environments was generally low (Supplementary Table S9a). Notably*, Stappia* was detected across a wide depth range within the Mariana Trench region, spanning from bathypelagic depths of 4,000 m and 6,010 m to hadal depths of 7,000-11,000 m, with estimated relative abundances ranging from 0.01% to 0.05% (Supplementary Table S9b). Additional detections were recorded in bathypelagic seawater at 2,000 m (0.09-0.11%) and a North Pacific sediment core recovered at 2,173 m water depth (0.13%). Considerably higher relative abundances were observed in cold seep metagenomes from the Gulf of Cádiz (1.43-2.23%), with further detection in cold seep bottom water from the South China Sea (0.03%) (Supplementary Table S9b). The occurrence of *Stappia* across geographically distant and environmentally distinct deep-sea habitats highlights its broad ecological distribution, while its relatively high abundance in several cold seep metagenomes warrants further investigation of its potential involvement in sulfur and nitrogen cycling.

**Fig. 7.**
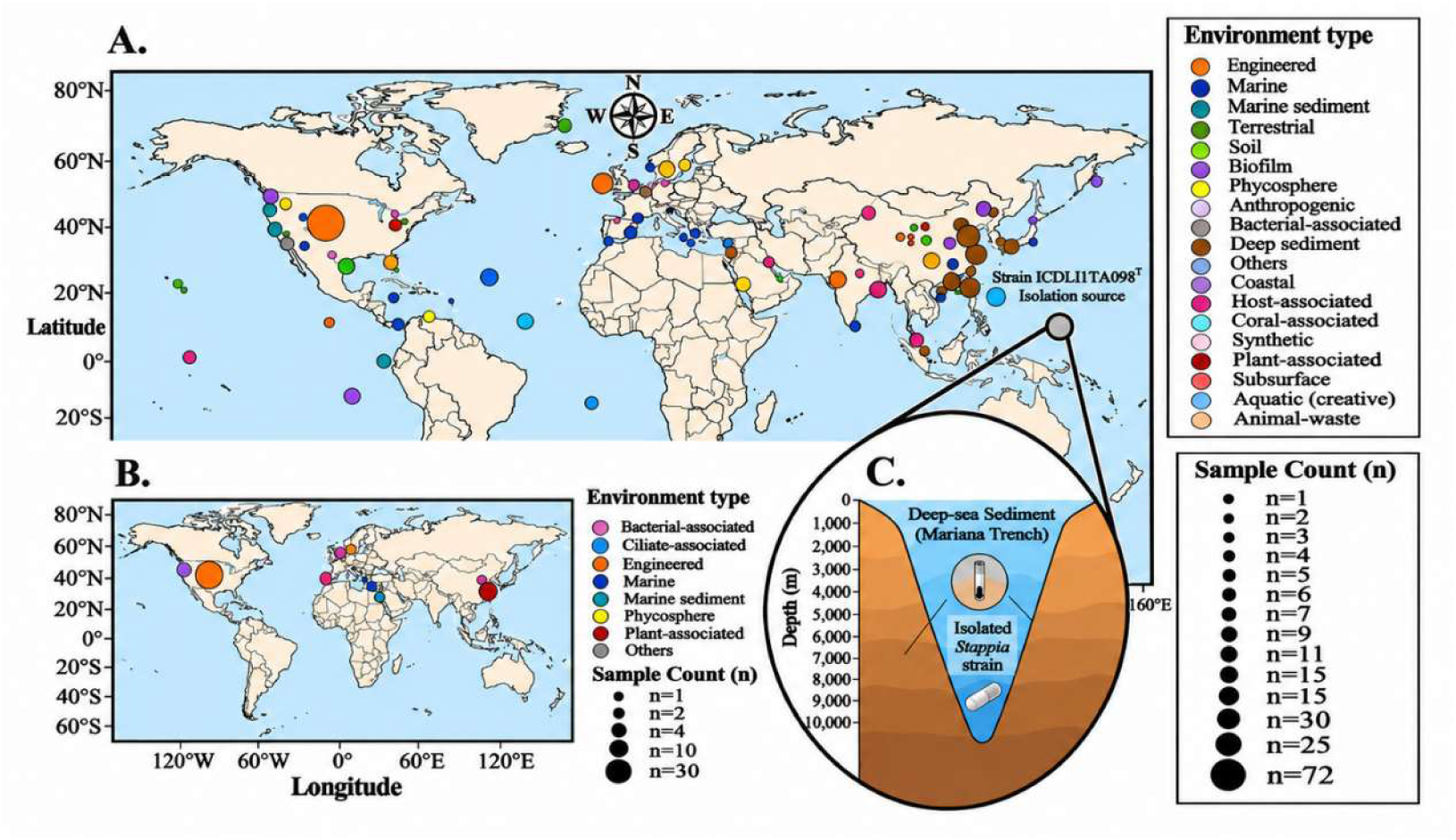
Global distribution of the genus *Stappia*, strain ICDLI1TA098^T^ and its conspecific MAG. A. Prevalence of *Stappia* across 913,071 public metagenomes, categorized by Environment type (sample counts indicated by circle size). B. Occurrence of the conspecific MAG *Stappia* sp048268045. C. Visualization of the isolation source for our novel strain ICDLI1TA098^T^ from hadal zone.

The conspecific lineage represented by MAG *Stappia* sp048268045, which shares >99% ANI and AAI with strain ICDLI1TA098ᵀ, exhibited a similar distribution pattern, with peak relative abundances in the phycosphere, sludge, and wastewater, but low relative abundances in marine sediments, seawater and soil (Fig. 7B; Supplementary Table S9c). The isolation of strain ICDLI1TA098ᵀ from Mariana Trench sediment at a depth exceeding 9,000 m contrasts with this distribution pattern, suggesting that this species occupies a broader ecological range than previously recognized. Although cultured representatives of *Stappia* have been recovered from diverse habitats, including marine and coastal sediments, seawater, tidal flats, marine invertebrates, rhizosphere soil, and coastal hot springs, reports from hadal environments remain limited. The isolation of strain ICDLI1TA098ᵀ therefore extends the documented habitat range of cultured *Stappia* to the hadal zone.

#### Detection of ICDLI1TA098ᵀ-related ASVs in Mariana Trench sediment

Amplicon sequencing of the Mariana Trench sediment sample identified nine ASVs affiliated with the family *Stappiaceae*, accounting for 39 of 19,998 quality-filtered reads (0.195%). BLASTn comparison of the primer-free V4 region (∼253 bp) of the 16S rRNA gene of strain ICDLI1TA098ᵀ revealed 100% sequence identity (253/253 bp) with one ASV (ID-a03e47d4c038b9e0e32ccbdb0da80), whereas the remaining eight ASVs exhibited 83.5-96.0% identity (Supplementary Table S9d). The exact V4 match supports the environmental occurrence of ICDLI1TA098ᵀ or a closely related lineage independently of cultivation, although the limited taxonomic resolution of this region precludes definitive strain-level identification. Together with the metagenomic detection of *Stappia* in the Mariana Trench region, these findings highlight the potentially overlooked occurrence and phylogenetic diversity of members of this lineage in hadal ecosystems.

## LIMITATIONS AND FUTURE PERSPECTIVES

A limitation of this study is that the findings are based on a single hadal isolate, whose maximum tolerated pressure in the laboratory (40 MPa) falls short of the in-situ pressure (∼90 MPa) at its sampling depth (>9,000 m), suggesting the strain is piezotolerant rather than obligately piezophilic. Although comparative genomic analysis identified several stress-response and membrane-remodeling features potentially associated with pressure tolerance, their roles and expression under high-pressure conditions remain uncharacterized. Furthermore, while *Stappia* was detected across a 4,000 m to >9,000 m depth gradient in the Mariana Trench, the exact metabolic activity and ecological function of this lineage at hadal depths remain inferred from genomic potential and cultivation at lower pressures. Future work with additional hadal *Stappia* isolates, combined with transcriptomic and functional analyses (e.g., gene knockout or complementation studies) under high-pressure conditions, will be essential to validate these findings and to elucidate the molecular mechanisms underlying piezotolerance in this genus.

## CONCLUSIONS

Strain ICDLI1TA098ᵀ represents the first hadal isolate of *Stappia* and the first cultured representative of a genomically defined conspecific lineage previously represented by a MAG. The strain tolerated hydrostatic pressures up to 40 MPa and exhibited general stress-response and membrane-remodeling features, rather than the genomic features commonly associated with obligate piezophily. Physiologically, it oxidized thiosulfate and sulfide and reduced nitrate to N₂O under anoxic conditions, demonstrating sulfur-oxidation and incomplete-denitrification capabilities. Comparative genomic analysis revealed that the potential for sulfur oxidation and incomplete-denitrification are widespread among *Stappia* genomes. The detection of *Stappia* across a depth gradient in the Mariana Trench (from ∼4,000 m to >9,000 m), combined with the 100% V4 ASV match in the native hadal sediment, provides direct evidence that this lineage is indigenous to the trench ecosystem. The occurrence of *Stappia* in wastewater and sediment environments highlights the need to investigate its potential contribution to N₂O production, although its environmental significance remains unresolved. Overall, this study expands the known phylogenetic, ecological, and metabolic diversity of *Stappia* and establishes strain ICDLI1TA098ᵀ as a cultured model for investigating pressure tolerance and nitrogen transformations. Future high-pressure experiments, coupled with transcriptomic and functional analyses, will be essential to determine how hydrostatic pressure influences denitrification and to clarify the ecological roles of *Stappia* in hadal environments.

## DESCRIPTION OF *STAPPIA SULFUROXIDANS* SP. NOV

*Stappia sulfuroxidans* (sul.fur.o’xi.dans. L. neut. n. sulfur; N.L. pres. part. *oxidans*, oxidizing; N.L. fem. pres. part. *sulfuroxidans*, sulfur-oxidizing), referring to the ability of the strain to oxidize reduced sulfur substrates. Cells are Gram-negative, rod shaped, and motile by means of a polar flagellum. Colonies on marine agar are circular, smooth, and pale yellowish-beige colored. Growth occurs at temperatures between 4 and 45°C (optimum 25°C), at pH 5.0-9.0 (optimum pH 7.0), and in the presence of 0.5-6.0 % NaCl (optimum 2.0-3.0 %, w/v). The strain is piezotolerant, with growth observed at hydrostatic pressures ranging from 0.1 to 40 MPa (optimum 0.1 MPa). It grows aerobically as a chemolithoheterotroph; however, it can also grow anaerobically utilizing nitrate as an electron acceptor. The strain is catalase-negative and oxidase-positive. Nitrate is reduced to nitrite and nitrous oxide, and the genetic repertoire for sulfur oxidation is present. The major cellular fatty acids are C18:1 ω9c (41.02%), C18:1 (28.65%), C19:1 (16.43%), and C16:0 (7.69%); hydroxy fatty acids are absent. The G + C content of the genomic DNA is 66.0 mol %. The type strain is ICDLI1TA098ᵀ (phylum *Pseudomonadota*, class *Alphaproteobacteria*, family *Stappiaceae*, genus *Stappia*), which was isolated from a deep-sea sediment sample from the Mariana Trench at a depth of >9,000 m. Its isolation expands the known ecological range of the genus beyond engineered and shallow marine habitats.

## ACKNOWLEDGMENTS

We are grateful to the captains and crew of the R/V Tan Suo Yi Hao during cruise TS21-2, and to the IC-DLI expedition team for providing the Mariana trench sediment sample used in this study. This work was financially supported by the National Natural Science Foundation of China (Grant No. 42230401 and W2511038).

## DATA AVAILABILITY

The genomic data of *Stappia sulfuroxidans* strain ICDLI1TA098^T^ are available in the NCBI database under the BioProject <u>PRJNA1289374</u>, BioSample <u>SAMN49888085</u>, SRA accession <u>SRR38385195</u>, and genome assembly accession <u>JBTZBT010000000</u>. The 16S rRNA gene sequences have been deposited in NCBI under the accession number <u>PV916031</u>. The raw 16S rRNA gene sequencing data for the Mariana Trench sediment sample is available in the NCBI Sequence Read Archive (SRA) under accession number <u>SRR40438137</u>.

